# Threshold-dependent control of gene expression timing and information by microRNAs

**DOI:** 10.64898/2026.12.23.776346

**Authors:** Raffaella Renzulli, Mathéo Aksil, Carla Bosia, Silvia Grigolon

## Abstract

The timing of cellular events such as proliferation, apoptosis and differentiation is often set by the time a regulatory molecule takes to reach a threshold. Because gene expression is stochastic, this time varies between cells, depending on circuit architecture. We study how microRNAs (miRNAs), pervasive post-transcriptional regulators in eukaryotes, shape the timing of target expression. For a single miRNA titrating a single target mRNA, we compute the target’s first-passage time (FPT) to a threshold by combining the van Kampen system-size expansion with FPT theory, treating threshold recrossings through a renewal equation. Predictions agree well with Gillespie simulations, even at low molecule numbers. The miRNA’s effect depends on the threshold choice. At half the target steady state, stronger miRNA–target coupling accelerates threshold crossing but increases its variability, as known for negative regulation. At a fixed number of molecules, with transcription readjusted accordingly, miRNA regulation reduces timing variability across a wide, biologically plausible parameter range, where the FPT distribution also carries more information than in both the unregulated circuit and the relative-threshold strategy. Our results suggest that miRNA-mediated titration can ensure precise timing, raising the question of whether natural circuits are also selected to minimise FPT fluctuations.

## I. INTRODUCTION

Living systems rely on a dynamically reorganising network of biochemical reactions, which must be precisely coordinated in both space and time. From cells to tissues and organisms, the timing of biological events is therefore crucial at and across all scales. Despite the intrinsic variability present at each of these scales, events such as cell proliferation, apoptosis and cell differentiation, for example, must occur with high temporal precision for organisms to survive. Many of these events are normally triggered when regulatory proteins reach a threshold concentration, thereby activating pathways that implement specific cellular functions or developmental programs [1–5]. However, due to the intrinsic stochasticity of gene expression, the time required to reach such thresholds can fluctuate significantly [6]. Previous studies have shown that the nature of these fluctuations depends strongly on the structure of the underlying gene regulatory network, or motif [7–10]. For example, Ref. [9] showed that positive feedback, i.e. circuits in which proteins activate their own expression, displays an optimum in timing fluctuations as a function of the feedback strength, whereas negative feedback tends to increase this noise. This raises the question of whether, and how, molecular circuits implement optimal strategies to minimise this noise and, since these circuits are the product of evolution, which dynamical advantages may underlie their selection. Ref. [9], for instance, showed that, for an induced gene, timing variability is minimal when the protein threshold is half of its steady-state value. The same study also showed that self-repression reduces timing noise for thresholds that must be reached quickly, whereas self-activation is optimal at longer times. More recently, it has also been shown how memory in chemical reactions and burst chains can indeed contribute to modulate timing and its variability [11].

All the aforementioned works make use of First-Passage Time (FPT) theory, which constitutes a natural framework to investigate timing in stochastic processes. In fact, FPT theory characterises the time a stochastic process takes to hit a boundary, reach a target, or attain a specific state for the first time [12, 13]. Originally developed for Brownian particles, FPT theory has since been applied to a variety of fields, from general complex networks to biophysics and finance [13]. Specifically, FPT theory allows one to compute the first-passage time distribution and its moments given i) a stochastic process, ii) a target state and iii) the time scales set by the parameters of the process. In the context of gene expression, the stochastic process is the intrinsically noisy dynamics of gene expression itself, the target state is the mRNA or protein threshold level that must be reached to switch on a given cellular program, and the relevant time scales are set by the chemical rates characterising the chemical reactions at play. FPT theory therefore constitutes a powerful technical framework for the study of timing variability in gene expression.

Inspired by these works, we consider here a class of regulatory circuits that is pervasive in eukaryotic cells, i.e., microRNA (miRNA)-based circuits. miRNAs are short non-coding RNAs that regulate gene expression post-transcriptionally. Since their discovery in the 1990s [14], miRNAs have been the subject of intense study. They are involved in development, disease and inflammation [15–18], and have recently been used for testing and drug development in these contexts [18, 19]. Quantitative studies have also revealed subtler properties of miRNAs, such as their ability to fine-tune the expression of their targets by reducing protein noise [20–23], and to induce bimodal protein distributions in the regime of strong miRNA-target titration or in the presence of transcriptional bursts [24–26]. Moreover, since a single miRNA can interact with multiple targets [27], they can mediate crosstalk among their targets, thereby establishing selective communication channels and modulating target correlations and mutual information [24, 28–30]. More recently, the study of miRNA-mediated regulation has been extended to dynamical properties, showing that miRNAs can also control target timing and its fluctuations in the regime of high molecule number [31] and increase their target fold-repression if expressed at particular frequencies [32].

In this work, we investigate a minimal regulatory circuit involving a single miRNA and its target gene, focussing on how negative regulation through a titrative interaction between target mRNA and miRNA [22] shapes gene expression timing and its variability. In particular, we explore how these properties depend on the strategy adopted to define the target threshold. To this end, we develop an analytical framework to characterise mean first-passage times and their fluctuations, combining the van Kampen system-size expansion with first-passage-time theory. We then validate our analytical predictions against stochastic simulations based on the Gillespie algorithm. Our results reveal a crucial role of the threshold-selection strategy in determining the impact of negative regulation on first-passage-time variability. When the threshold is fixed at half the steady-state value of the species of interest, our analysis recovers previous findings [9]: negative regulation accelerates first passage, but at the cost of increased variability. Strikingly, however, this picture changes when the threshold is defined in absolute terms and the system is allowed to readjust its kinetic parameters, such as the target transcription rate. In this case, we identify a broad region of biologically plausible parameter space in which negative regulation not only accelerates first passage but also reduces its variability and the FPT distribution carries more information compared with the non-regulated circuit. This finding challenges the notion that negative regulation necessarily comes at the expense of temporal precision and raises a fundamental question: could temporal precision itself be an evolutionary advantage shaping the architecture of miRNA-mediated negative regulatory circuits?

## II. MATERIALS AND METHODS

### A. Minimal model of miRNA-mediated gene regulation

We define a minimal gene regulatory circuit made of a miRNA *S* and its target *R* whose concentrations in a cell of volume *V* are given by *ϕ*_*S*_ = *n*_*S*_*/V* and *ϕ*_*R*_ = *n*_*R*_*/V* respectively, where *n*_*S*_ and *n*_*R*_ are the number of molecules of each species.

We assume that the target and the miRNA can be produced and degraded with constant rates as follows:

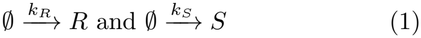

and

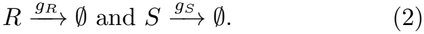

The miRNA and the target can bind with rate *g* such as:

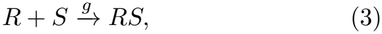

where *RS* is the miRNA-target complex, representing a simplification of the RISC machinery.

The miRNA-target complex can either be wholly degraded, such that:

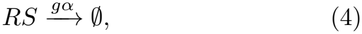

or release the miRNA while degrading the target, as follows:

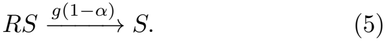

The constant *α* therefore represents the probability of miRNA being degraded along with the target mRNA. The overall circuit is represented in Fig. 1a.

**FIG. 1.**
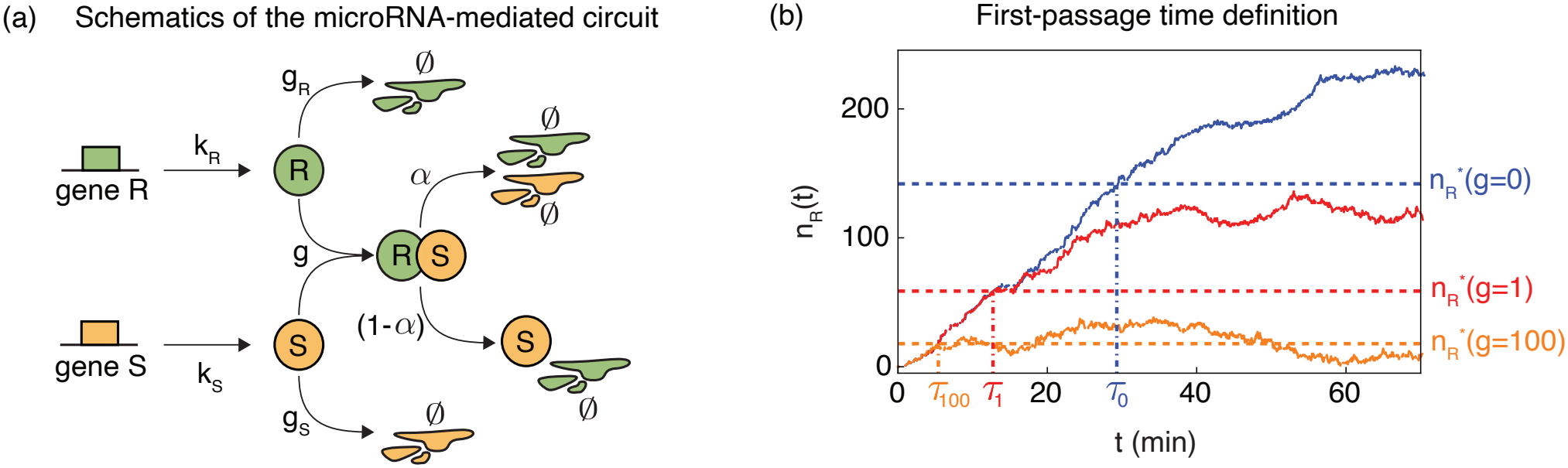
Model and first-passage time definition. (a) Schematics of the miRNA-mediated gene regulatory circuit analysed in this work. As defined in the paper, *R* and *S* respectively indicate the target and the miRNA. Arrows represent the chemical reactions and are labelled with their corresponding reaction rate, as explained in the text. In our system of equations, we assume that complex degradation is fast compared to the other reactions in the system. As such, the complex *RS* is assumed steady and does not appear explicitly in the equations. (b) Schematics of the definition of the first-passage time, *τ*, in this context showing the Gillespie time trajectories obtained for the target number of molecules, *n*_*R*_(*t*), for different values of the coupling rate between the miRNA and the target. Horizontal dashed lines indicate the threshold, 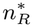, whereas vertical dotted-dashed lines indicate the first-passage time, *τ*, i.e., that first time at which the time trajectory crosses 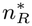. Legend shown as inset. Other parameters are: *k*_*R*_ = 0.0027 nM min^*−*1^, *g*_*R*_ = 0.024 min^*−*1^, *k*_*S*_ = 0.0012 nM min^*−*1^, *g*_*S*_ = 0.012 min^*−*1^, *α* = 0.5 and *V* = 2522 molecules/nM. For each data point, the threshold 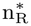 is always taken equal to half of the target steady-state value.

Following previous works (e.g.,[25, 28]), we assume the miRNA-target complex to be steady. This allows us to obtain the final, deterministic, system of Ordinary Differential Equations (ODEs) describing the time evolution of the concentrations of the target and the miRNA as follows:

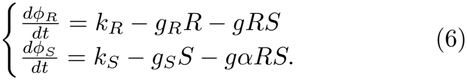

This system of equations represents the mean-field, noiseless, limit of the dynamics. It can be shown that Eqs. 6 display one single stable steady-state solution only for any value of each parameter.

Although instructive, a deterministic, noiseless, analysis cannot unveil any link between noise management and network structure nor take into account the effect of high fluctuations in extreme yet actual regimes, such as that of low number of molecules.

Therefore, we define *P* (*n, t*) as the probability of observing *n* = (*n*_*R*_, *n*_*S*_) molecules at time *t*. From the set of chemical reactions previously listed we can write the Chemical Master Equation (CME) for this system as follows:

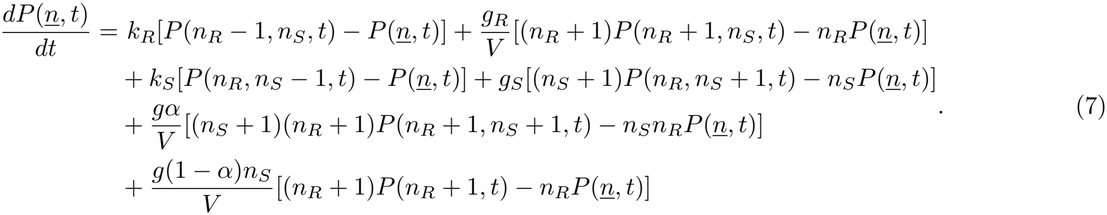

Because of the non-linear interaction between the miRNA and its target, Eq. 7 is not exactly solvable. For this reason, over the years, several different approximation schemes have been developed and applied to obtain at least the moments of the steady-state distribution (e.g., [28, 33, 34]). We propose hereby to make use of the well-known van Kampen (VK) approximation [35] to quantitatively investigate the effects of miRNAs on FPT distributions. This approach was used and proven to be powerful in simple cases of bursty gene expression [10]. Here, by applying it to our model, we extend it to non-linear interactions. In the following, we briefly illustrate how the VK system-size expansion works and how it can be applied to the study of FPT distributions.

### B. Calculation of FPT distributions by van Kampen system-size expansion

The van Kampen system-size expansion allows one to approximate the solution of the CME, Eq. 7, in the limit of large cell volume *V* [35]. Its complete derivation for the miRNA-mediated circuit considered here can be found in [25, 34]. Here, we briefly summarise the recipe as follows:

1. we separate the molecule number, *n* = (*n*_*R*_, *n*_*S*_), into two contributions: i) a deterministic part, proportional to *V*, and ii) a fluctuating part, proportional to *V* ^1*/*2^:

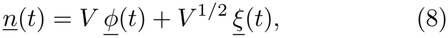

where *<u>ϕ</u>* = (*ϕ*_*R*_, *ϕ*_*S*_) are the mean-field concentrations of the target and miRNA, and *<u>ξ</u>* = (*ξ*_*R*_, *ξ*_*S*_) are the fluctuations around them. The probability distribution of the fluctuations is denoted by Π(*<u>ξ</u>, t*)*≡ P* (*V <u>ϕ</u>*(*t*) + *V* ^1*/*2^*<u>ξ</u>, t*). At this stage, no assumption is made on the shape of Π;
2. we insert Eq. 8 into the CME and re-write it in terms of the so-called step operators, i.e., the operators that change the number of molecules by *±* 1. We then expand these operators in powers of *V* ^*−*1*/*2^, i.e., in derivatives of Π with respect to *ξ*;
3. collecting terms of the same order in *V* :
  - the terms of order *V* ^1*/*2^ give the mean-field equations Eqs. 6;
  - the terms of order *V* ^0^ give a linear Fokker–Planck equation for the fluctuations, i.e.:

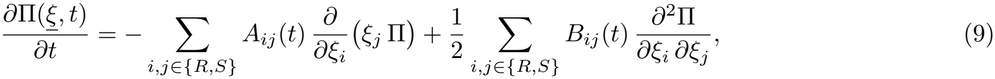

whose drift matrix *A* and diffusion matrix *B*, both evaluated along the deterministic trajectory *ϕ*(*t*), are given by:

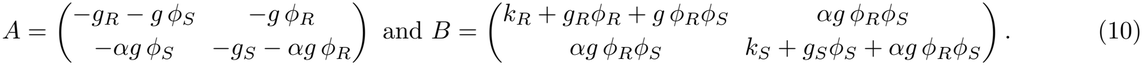
  Because the drift in Eq. 9 is linear in *<u>ξ</u>* and the diffusion is independent of *<u>ξ</u>*, the equation is exactly solvable. For a deterministic initial condition, Π(*<u>ξ</u>*, 0) = *δ*(*<u>ξ</u>*), its solution is at all times a bivariate Gaussian with zero mean and covariance matrix *C*_*ij*_(*t*) = ⟨*ξ*_*i*_*ξ*_*j*_⟩(*t*).
4. Multiplying Eq. 9 by *ξ*_*i*_*ξ*_*j*_ and integrating by parts over *ξ* gives *Ċ* = *AC* + *C A*^*⊤*^ + *B*. Since *C* is symmetric, this reduces to three ODEs:

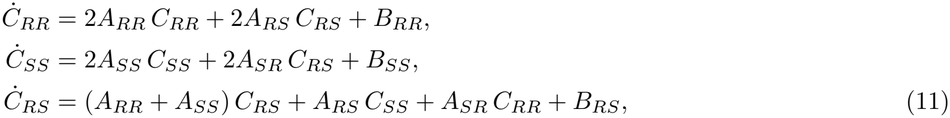

which we can integrate numerically together with Eqs. 6, with initial conditions *<u>ϕ</u>*(0) = <u>0</u> and *C*(0) = 0.

Next, assuming as initial condition zero number of molecules in the system, i.e., *n*_*R*_(0) = 0 and *n*_*S*_(0) = 0, we define the first-passage time (FPT) *τ* as the first time at which the number of target molecules reaches a given threshold 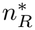:

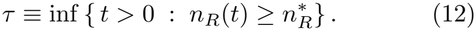

This choice of zero molecules as the initial condition is motivated by two considerations. From a theoretical point of view, it is unbiased, since it does not depend on the choice of model parameters. Experimentally, molecule tracking can effectively start from zero molecules [7].

For each parameter set, we started by taking the threshold as half of the deterministic steady-state value,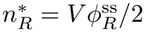. This definition is illustrated in Fig. 1b for different values of the miRNA–target coupling *g*; for clarity, only stochastic trajectories obtained with the Gillespie algorithm [36] are shown there. Since in reality *n*_*R*_ is an integer variable, whereas in the continuous (Gaussian) description is not, we take this into account by placing the threshold at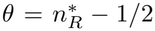 this constitutes a standard continuity correction for the discreteness of *n*_*R*_ in order to avoid overestimates of FPTs.

We then define the *survival probability S*(*t*) as the probability that the threshold has not been reached up to time *t*:

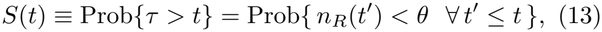

where 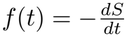 is the FPT probability density. The moments of *τ* follow directly from 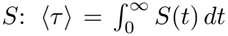 and 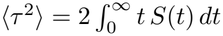.

Eq. 9 describes the free process, i.e., the case in which trajectories are not stopped when they reach the threshold and, because of fluctuations, can cross it again over time. From it one can compute *S*_*free*_(*t*) as follows:

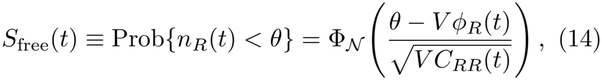

where Φ_*N*_ is the standardised normal cumulative distribution function. In general *S*_free_(*t*) *≥ S*(*t*), because *S*_free_ also counts trajectories that crossed the threshold and came back below it. The two coincide only if recrossings are negligible, which happens when the deterministic drift carries ⟨*n*_*R*_⟩ through *θ* much faster than fluctuations can bring it back. This is the case for weak coupling *g*, but not for strong coupling, as shown in Fig. 1b increasing *g* (orange curve, *g* = 100 (nM min)^*−*1^. There the steady state 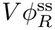 is small, a part of the stationary distribution lies below *θ*, and *S*_free_(*t→ ∞*) *>* 0 while the true *S*(*t → ∞*) = 0. Therefore, using *S*_free_ only to compute the FPT density gives a wrong result, overestimating the tails of the distribution with respect to the actual simulated case.

To sort this problem out, one has to define an absorbing boundary at *n*_*R*_ = *θ*. To impose such an absorbing boundary at *θ* without solving Eq. 9 with specific boundary conditions, we use the renewal decomposition [37]. The starting assumption is the following: every free trajectory that is above threshold at time *t* must have obviously crossed it for the first time at some *τ≤ t*. Strictly, the target alone is not a Markov process, since its future also depends on the miRNA, whose state at the moment of first passage carries memory of the target’s past trajectory [38]. We therefore adopt a Markovian closure: we approximate the miRNA distribution at first passage by its conditional distribution in the free process given *n*_*R*_(*τ*) = *θ*. This approximation is exact in the absence of regulation (*g* = 0) and is accurate when miRNA fluctuations relax faster than the target ones. It then follows that:

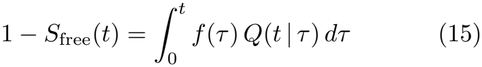

where Q(t| τ) ≡ Prob{*n*_*R*_(*t*) ≥ *θ* | *n*_*R*_(*τ*) = *θ*} is a transition probability of the free process whose functional form will be determined later, and the true FPT density *f* is the only unknown. Eq. 15 is an integral equation that, once *Q*(*t*|*τ*) is determined, can be solved for the FPT density.

To compute the transition probability of the free process, it is more convenient to work in the reference frame of the moving boundary, i.e., by defining 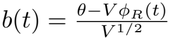. In this frame, the threshold condition on the number of target molecules simply becomes a threshold on the target noise term of the LNA, i.e., *ξ*_*R*_ *≥ b*(*t*), and *Q(t*| *τ) = Prob*{*ξ*_*R*_(*t*) ≥ *b*(*t*) | *ξ*_*R*_(*τ*) = *b*(*τ*)}.

Thanks to the LNA, we know the target noise distribution, which is Gaussian, as well as the time evolution of the first two moments of the target noise. By marginalising this distribution with respect to the miRNA, one can calculate explicitly *Q*(*t*| *τ*) which is given by:

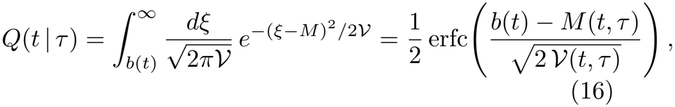

where *M* (*t, τ*) = ⟨*ξ*_*R*_(*t*)⟩ and *V*(*t, τ*) = Var[*ξ*_*R*_(*t*)]. In practice, we solved the integral equation Eq. 15 in Mathematica [39] in order to obtain the FPT distribution, *f* (*t*), and its moments. We analysed different cases as outlined in the next Section, comparing each time the analytical results with the outcome of the numerics obtained by implementing Gillespie simulations [36].

## III. RESULTS

### A. miRNA-mediated acceleration comes at the cost of increased timing variability

We first compared the FPT distributions obtained numerically from Gillespie simulations with those predicted analytically by the approach described above. In the absence of miRNA regulation (*g* = 0 (nM min)^*−*1^), Eqs. 6 reduce to a birth-death process, whose stationary distribution is Poissonian and whose FPT distribution can be computed straightforwardly [12]. As a sanity check, this limit is shown in Fig. 2a (blue histogram and thick dashed line). We then increased the miRNA-target coupling rate *g* logarithmically. Numerics and analytical predictions are in excellent agreement throughout (Fig. 2a). As *g* increases, the FPT distribution becomes increasingly skewed, with a progressively lower mean and heavy tails, both well captured by the theory (Fig. 2b).

**FIG. 2.**
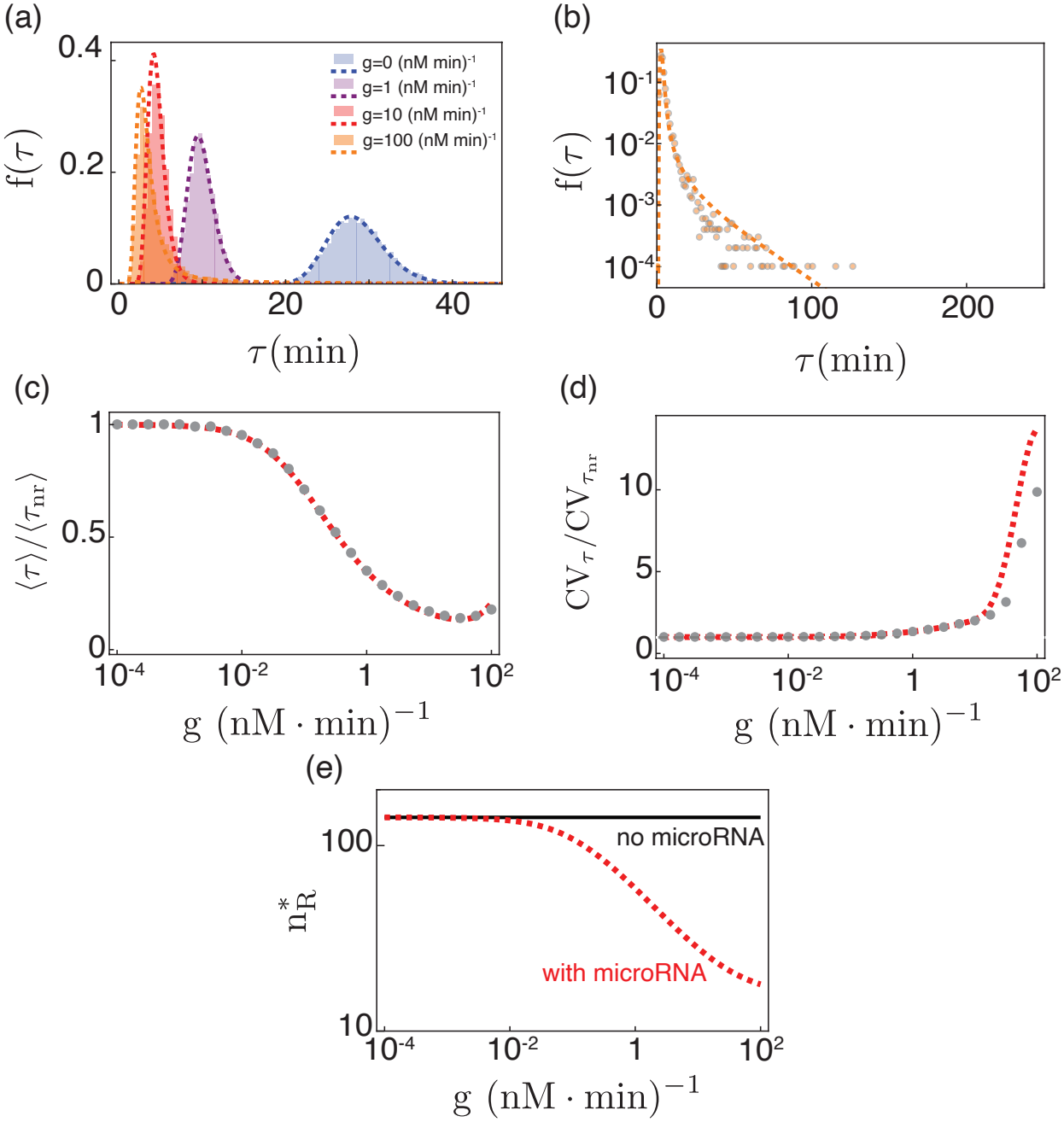
First-passage time distributions and their properties varying the interaction strength between the miRNA and its target. (a) First-passage time distributions, *f* (*τ*), for different values of the coupling rate between the miRNA and its target, *g*. Histograms represent the outcome of M=10^4^ Gillespie simulations whereas thick dashed lines represent the analytical results. Legend shown as inset. The same statistics is maintained for all numerical results shown in the paper. (b) Zoom for the first-passage time distribution obtained for *g* = 100 (nM min)^*−*1^ to highlight the long heavy tails (orange dashed line) and numerics (orange circles) that arise due to the intermittency induced in the target dynamics by the miRNA. (c) Ratio between the first-passage time mean, ⟨*τ* ⟩, and that obtained in the non-regulated case *g* = 0, ⟨*τ*_*nr*_⟩, as a function of the coupling rate between the miRNA and its target. Grey circles represent the outcome of the Gillespie simulations whereas red dashed thick lines represent the analytical results. (d) Ratio between the first-passage time coefficient of variation, *CV*_*τ*_, and that obtained in the non-regulated case 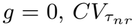, as a function of the coupling rate between the miRNA and its target. Grey circles represent the outcome of the Gillespie simulations whereas red dashed thick lines represent the analytical results. Other parameters are: *k*_*R*_ = 0.0027 nM min^*−*1^, *g*_*R*_ = 0.024 min^*−*1^, *k*_*S*_ = 0.0012 nM min^*−*1^, *g*_*S*_ = 0.012 min^*−*1^, *α* = 0.5 and *V* = 2522 molecules/nM. In practice, the value of *V* is equivalent to the conversion factor relating concentrations in nanomolars to number of molecules for a cell of radius *R* = 10 *µ*m. For each data point, the threshold 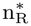 is always taken equal to half of the target steady-state value. The threshold 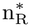 as a function of *g* is shown in (e) by a dashed red line. The thick black line shows the threshold level, 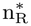, in the circuit in the absence of miRNA.

We then focussed on the statistical properties of the FPT distributions. To quantify how negative regulation by miRNAs affects the mean FPT, ⟨*τ*⟩, and its fluctuations, measured by the coefficient of variation *CV*_*τ*_, we computed their ratios to the corresponding quantities in the absence of regulation (*g* = 0 (nM min)^*−*1^), denoted ⟨*τ*_*nr*_⟩ and 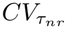, respectively. At low *g*, both ratios are equal to 1, i.e. the regulated and non-regulated cases are indistinguishable (Fig. 2c-d). As *g* increases, the mean FPT ratio decreases, consistent with the FPT distributions in Fig. 2a, whereas the fluctuations increase. In particular, the mean FPT ratio reaches a minimum close to *g* = 100 (nM min)^*−*1^, which coincides with the range where the increase in fluctuations becomes most pronounced, reflecting the emergence of heavy tails in the FPT distribution. Analytics and numerics remain in good agreement over the entire range of parameters analysed.

Since miRNA targets display a wide range of half-lives, from minutes to several hours [40, 41], we next investigated how the target degradation rate *g*_*R*_ affects the FPT distributions. Fig. 3a and b show the resulting mean FPT and CV ratios. As *g*_*R*_ is varied, the mean FPT ratio displays a minimum around *g*_*R*_ = 0.01 min^*−*1^, well predicted by the theory. The CV ratio, instead, displays a local maximum around *g*_*R*_ = 3.2 · 10^*−*3^ min^*−*1^ and then decreases, approaching 1 for large *g*_*R*_. This behaviour can be understood as follows. Since we fixed the miRNA-target coupling rate to *g* = 1 (nM min)^*−*1^, which lies in the physiological range measured, for example, in Ref. [22], miRNA regulation dominates at low *g*_*R*_ and the FPT distributions are far from the non-regulated case. Around *g*_*R*_ = 10^*−*3^ min^*−*1^, the ratio between *k*_*R*_ and *g*_*R*_ becomes comparable to the value of *g* imposed here, and the birth-death process starts competing with miRNA-mediated regulation (Fig. 3b and c). Increasing *g*_*R*_ further leads to a regime where regulation becomes negligible, and the FPT distributions again approach that of the birth-death process (Fig. 3b and d). Overall, the analytical approach predicts both the mean FPT and its fluctuations very well. A small discrepancy in the mean is observed at large *g*_*R*_, where the number of target molecules is very low (*n*_*R*_ *≃* 6), so that discreteness effects and statistical noise are both significant. Taken together, these results indicate that, when the threshold is set to half of the steady-state value, negative regulation by miRNAs reduces the mean first-passage time. However, fluctuations increase strongly at large *g* (strong miRNA affinity) and low *g*_*R*_ (long target half-life). This seems at odds with experimental observations [23] and suggests no benefit in terms of fluctuations of such a regulatory strategy for cellular timing.

**FIG. 3.**
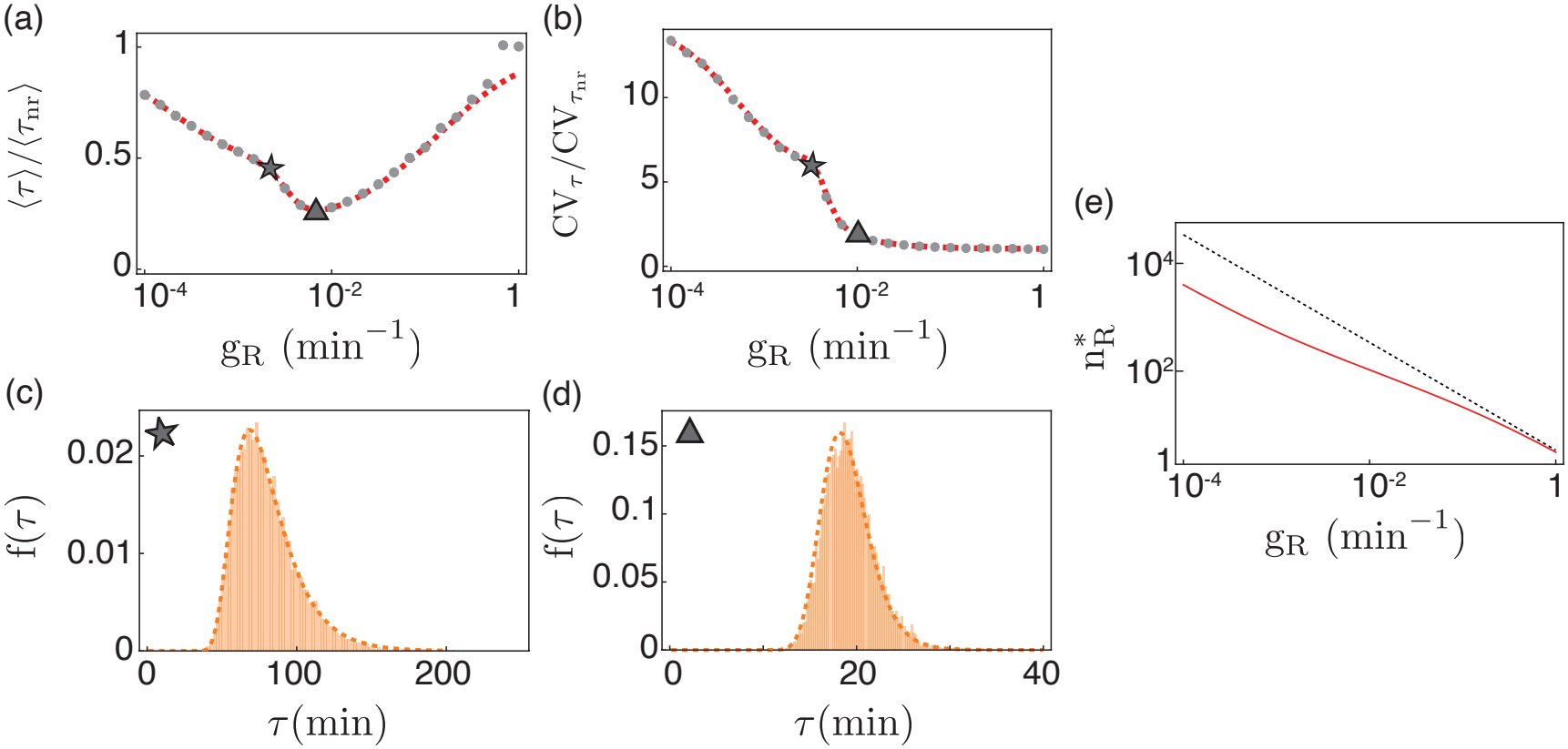
First-passage time distributions and their properties varying the target degradation rate. (a) Ratio between the first-passage time mean, ⟨*τ* ⟩, and that obtained in the non-regulated case *g* = 0, ⟨*τ*_*nr*_⟩, as a function of the target degradation rate *g*_*R*_. (b) Ratio between the first-passage time coefficient of variation, *CV*_*τ*_, and that obtained in the non-regulated case 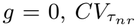, as a function of the target degradation rate *g*_*R*_. (c) and (d) Typical FPT distributions for two representative values of the target degradation rate *g*_*R*_, namely *g*_*R*_ = 3.2 *·* 10^*−*3^ min^*−*1^ (labelled with a star) and *g*_*R*_ = 0.01 min^*−*1^ (labelled with a circle) respectively. Other parameters are: *k*_*R*_ = 0.0027 nM min^*−*1^, *k*_*S*_ = 0.0012 nM min^*−*1^, *g*_*S*_ = 0.012 min^*−*1^, *α* = 0.5, *g* = 1 (nM min)^*−*1^ and *V* = 2522 molecules/nM. For each data point, the threshold 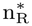 is always taken equal to half of the target steady-state value. The threshold 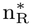 as a function of *g*_*R*_ is shown in (e) by a dashed red line. The thick black line shows the threshold level, 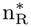, in the circuit in the absence of miRNA.

### B. Tuning transcription at a fixed threshold enables faster and more precise timing

Ref. [9] showed that, for an induced gene, timing variability is minimal when the threshold is half of the steady-state value, and that timing fluctuations can be further reduced by tuning the transcription rate. We therefore asked whether tuning the target transcription rate *k*_*R*_ to reach a fixed absolute threshold, rather than fixing *k*_*R*_ and reaching half of each steady state, could open a region of parameter space where both the timing and its fluctuations are reduced. To address this, we repeated the analysis above now fixing the target threshold 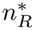. Experimental threshold values are usually measured for proteins and range from hundreds to thousands of molecules [42, 43] related to the number of targets by a factor of order 10 (see for example [44]). [45] measured a target threshold to be around a few hundreds of molecules. Therefore, we assumed 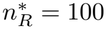 and then adjusted the target transcription rate so that 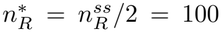 molecules. We started by varying the miRNA-target coupling rate *g*. Under this strategy, the mean FPT is always lower than or equal to that of the non-regulated case, with a minimum at *g ≃* 1 (nM min)^*−*1^, which corresponds to a biologically plausible value [22] (Fig. 4a). The CV ratio, instead, displays a low-*g* regime where it is comparable to the non-regulated case and a high-*g* regime where fluctuations exceed those of the non-regulated case (Fig. 4b). Interestingly, the two regimes are connected by a region of minimal fluctuations, located roughly at the minimum of the mean FPT. Again, the analytical approach excellently agrees with the numerics.

**FIG. 4.**
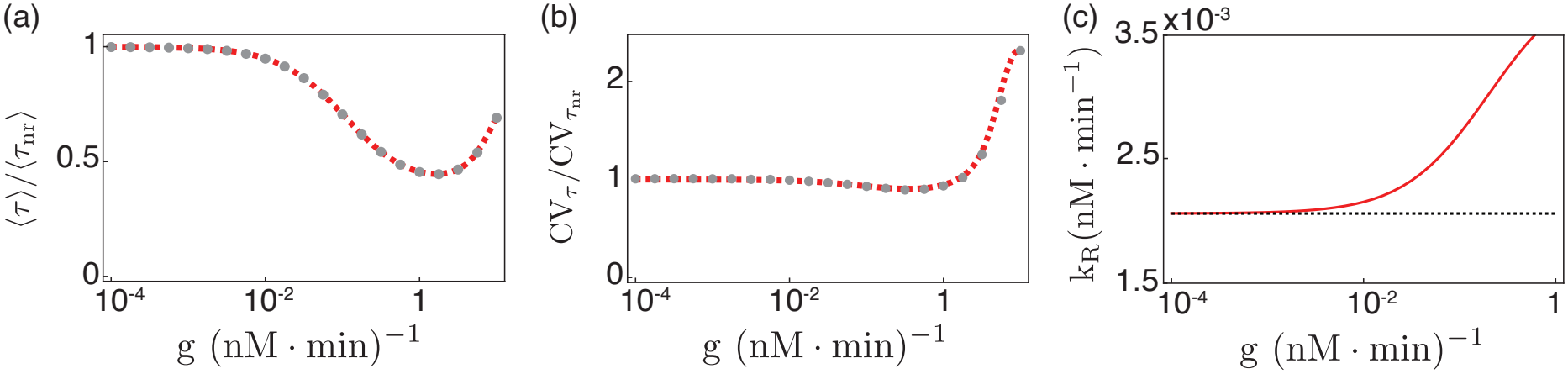
First-passage time mean and fluctuations with fixed threshold. (a) Ratio between the first-passage time mean, ⟨*τ* ⟩, and that obtained in the non-regulated case *g* = 0, ⟨*τ*_*nr*_⟩, as a function of the miRNA-target degradation rate *g*. (b) Ratio between the first-passage time coefficient of variation, *CV*_*τ*_, and that obtained in the non-regulated case 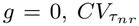, as a function of the miRNA-target degradation rate *g*. Other parameters are: *k*_*R*_ = 0.0027 nM min^*−*1^, *k*_*S*_ = 0.0012 nM min^*−*1^, *g*_*S*_ = 0.012 min^*−*1^, *α* = 0.5, *g* = 1 (nM min)^*−*1^ and *V* = 2522 molecules/nM. For each data point, the threshold 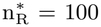 and the target transcription rate *k*_*R*_ is adjusted accordingly such that 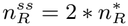. (c) Target transcription rate *k*_*R*_ as a function of *g* obtained by fixing the threshold 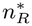 for the non-regulated case (black dashed line) and for the regulated case (red thick line).

### C. Threshold definition determines whether miRNA regulation can reduce timing fluctuations

To obtain a complete picture of the FPT properties of the regulated versus non-regulated cases under the two threshold strategies, we relied on the analytical predictions, given their excellent agreement with the numerics, and built phase diagrams of the mean FPT and CV ratios as functions of the target degradation rate and the miRNA-target coupling rate (Fig. 5). The first strategy, i.e. a threshold equal to half of the steady-state value (Fig. 5a and c), displays a region of minimal mean FPT at high miRNA-target coupling rates and short target half-lives; yet the CV ratio is always larger than 1, indicating that this strategy does not reduce fluctuations relative to the non-regulated case in any of the parameter regimes explored. In the second strategy, where the transcription rate *k*_*R*_ is adjusted to reach a fixed absolute threshold, the mean FPT decreases with decreasing half-life at fixed affinity, thus favoring unstable targets; at fixed half-life, instead, there is a region of minimal mean FPT, which broadens as the half-life increases (Fig. 5b). More importantly, the CV ratio is lower than 1 in a wide range of target degradation rates and miRNA-target coupling rates, and this region expands as the target becomes less stable (Fig. 5d). It should be noted that the minimal CV ratio lies in a range of parameters which is largely in agreement with measured or inferred physiological parameters [20, 22, 46].

**FIG. 5.**
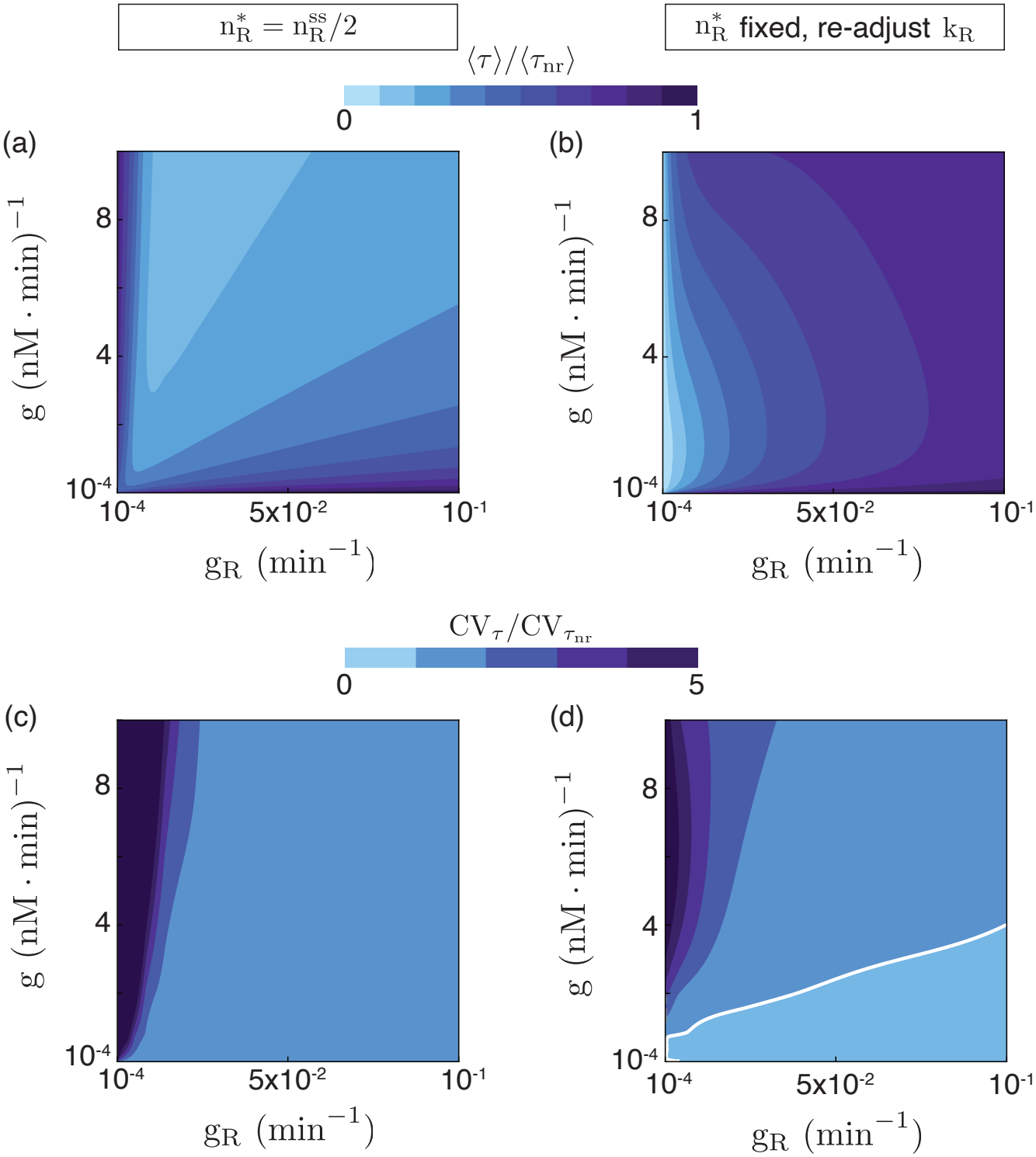
Summary statistics in the two different analysed scenarios. (a-b) Analytical phase diagrams of the ratio between the mean FPT in the regulated and non-regulated case, ⟨*τ* ⟩*/*⟨*τ*_*nr*_⟩, obtained by fixing the target threshold, 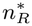, at half of its steady-state value (a) or by re-adjusting the target transcription rate *k*_*R*_ such that half of the target steady-state value is equal to an absolute threshold 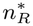 (b). (c-d) Same as in (a-b) but for the ratio between the FPT Coefficients of Variation in the regulated and non-regulated case 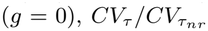. All parameters are taken as in previous figures other than the target degradation rate *g*_*R*_ and the miRNA-target joint degradation rate *g* which are being varied.

Overall, these results suggest that in the presence of negative regulation through titrative interactions, such as those mediated by miRNAs, speeding up cellular timing while minimising its variability is possible by re-adapting target transcription rates with an absolute threshold rather than a threshold adapted to the chemical kinetic properties of the circuit itself.

### D. Absolute-threshold regulation increases the information content of first-passage-time distributions

We next asked whether miRNA-mediated regulation can increase the information content of target expression dynamics, and whether this depends on how the expression threshold is defined. Specifically, we investigated whether the FPT distributions contain information beyond that expected from a memoryless process with the same mean first-passage time, as that of an unregulated gene which is transcribed and degraded.

As a reference, we thus considered a Poisson process, whose waiting times follow an exponential distribution. For each FPT distribution *f* (*τ*), we considered an exponential distribution with the same mean FPT, ⟨ *τ*⟩. The uncertainty associated with a continuous distribution is quantified by its differential Shannon entropy, 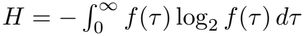.

Among all distributions defined for *τ ≥* 0 with a given mean, the exponential distribution has the largest entropy, *H*_exp_ = log_2_(*e*⟨*τ*⟩). We thus define the information content of the FPT beyond the Poisson reference as

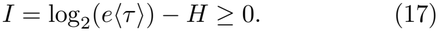

This quantity, expressed in bits, measures how much the FPT distribution departs from the exponential waiting-time statistics of a memoryless process with the same mean. It vanishes when the FPT distribution is exponential and increases as the distribution acquires a more structured, non-Poisson temporal profile. Importantly, *I* is invariant under a rescaling of time, *τ → cτ*, and therefore does not depend on the mean FPT itself. This allows us to compare the information content of different regulatory strategies independently of their effects on the overall speed of target expression.

To quantify the effect of miRNA regulation, we calculated Δ*I*_*k*_(*g*) = *I*_*k*_(*g*) *− I*_*k*_(0), where *k* = 1 and *k* = 2 denote the relative and absolute threshold strategies, respectively. Positive values indicate that regulation increases the information content of the FPT relative to the unregulated case, whereas negative values indicate an information loss.

Fig. 6 reveals a striking difference between the two thresholding strategies. With a relative threshold, miRNA regulation consistently reduces the information content of the FPT: Δ*I*_1_ is negative for all *g >* 0 and decreases monotonically with increasing interaction strength. By contrast, with an absolute threshold, regulation can increase the non-Poisson information content of the FPT. In this case, Δ*I*_2_ is positive at weak-to-intermediate interaction strengths, reaching values of approximately 0.15 bits (Fig. 6b), before becoming negative at stronger coupling. Although quantitatively modest, this increase represents a systematic, interaction-strength-dependent enhancement of the information content of the FPT distribution.

**FIG. 6.**
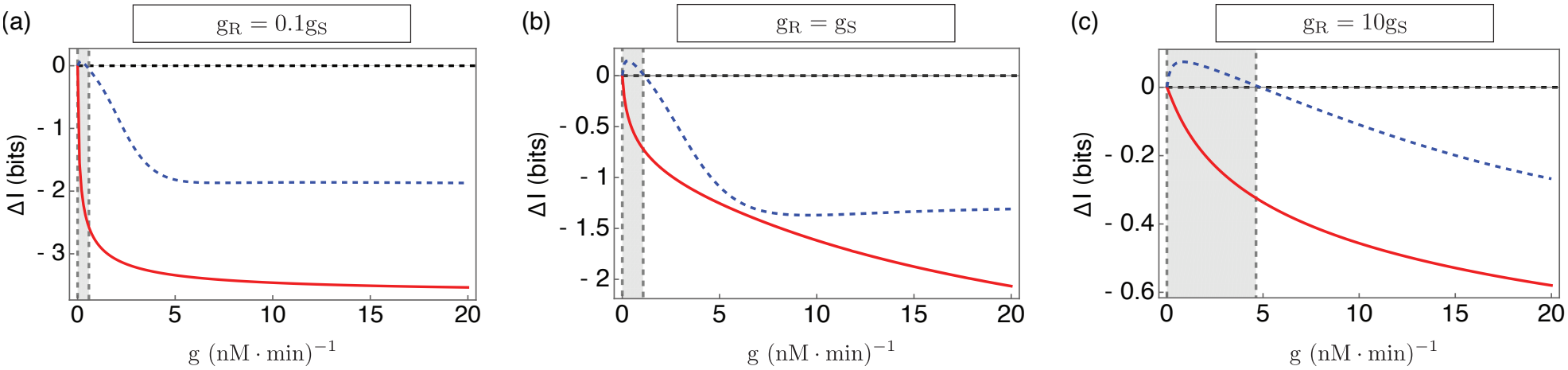
Excess FPT information for the two threshold strategies. (a–c) Excess information Δ*I* carried by the FPT distribution, relative to the unregulated case (*g* = 0), as a function of the miRNA-target interaction rate *g*, for target degradation rates *g*_*R*_ = 0.1 *g*_*S*_ (a), *g*_*R*_ = *g*_*S*_ (b) and *g*_*R*_ = 10 *g*_*S*_ (c), where *g*_*S*_ is the miRNA degradation rate. Red solid lines: relative threshold, set to half of the steady-state target level. Blue dashed lines: absolute threshold. Grey shaded areas: range of *g* in which the absolute-threshold strategy yields a lower CV than in the unregulated case. Black dashed lines: Δ*I* = 0. All other parameters are as in previous figures.

Remarkably, the parameter region in which the absolute-threshold strategy increases the information content coincides with the region in which it reduces the CV below its unregulated value (grey shaded areas). Both regions expand as the target degradation rate increases, extending up to *g ≃* 5 (nM *·*min)^*−*1^ for *g*_*R*_ = 10 *g*_*S*_ (Fig. 6c). At stronger coupling, the information content decreases relative to the unregulated case for both strategies, although this loss becomes progressively smaller as target turnover increases. Indeed, the magnitude of Δ*I*_*k*_ decreases from a few bits at *g*_*R*_ = 0.1 *g*_*S*_ to a fraction of a bit at *g*_*R*_ = 10 *g*_*S*_.

Together, these results show that the definition of the expression threshold determines not only whether miRNA regulation increases or decreases timing variability, but also whether it enhances the non-Poisson information content of the FPT distribution. In particular, adjusting target transcription to reach an absolute expression threshold allows miRNA regulation to increase the information content of expression timing, precisely in the parameter regime where timing fluctuations are reduced.

## IV. DISCUSSION

In this work, we studied how post-transcriptional negative regulation by miRNAs shapes the timing of target expression and its variability. We considered a minimal circuit in which a single miRNA titrates a single target mRNA, and we developed an analytical framework for the first-passage time of the target to a threshold by combining the van Kampen system-size expansion with FPT theory. Strong miRNA-target coupling makes threshold recrossings non-negligible, so that the survival probability of the free process alone overestimates the tails of the FPT distribution. We accounted for this by imposing an absorbing boundary through a renewal equation, without directly solving the Fokker-Planck equation with explicit boundary conditions. The resulting predictions agree well with Gillespie simulations over the entire range of parameters analysed, including the heavy tails that emerge at strong coupling and in the regime of very low number of molecules. Our results thus extend a framework previously applied to simpler models of bursty gene expression [10] to systems involving nonlinear regulatory interactions.

Our central finding is that the effect of miRNA-mediated regulation on timing precision depends critically on how the target threshold is defined. When the threshold is set to half of the target steady-state expression level, miRNA regulation accelerates first passage but does so at the cost of increased fluctuations. In this setting, the coefficient of variation (CV) of the FPT remains higher than in the non-regulated case throughout the parameter regimes explored, with the increase being particularly pronounced at strong miRNA–target coupling and for long-lived target mRNAs. This result is consistent with previous findings that negative regulation can accelerate first-passage dynamics while increasing their variability [9].

A markedly different picture emerges when the threshold is instead fixed at an absolute number of molecules and the target transcription rate is adjusted accordingly. Under this condition, miRNA regulation can achieve both faster and more precise timing: the mean FPT is always lower than or equal to that of the corresponding non-regulated system, while the CV falls below the non-regulated value over a broad region of parameter space. Importantly, the parameter region in which timing variability is reduced expands as the target mRNA becomes less stable relative to the miRNA, indicating that the beneficial effects of absolute-threshold regulation are favoured when target turnover is faster. The strongest reduction in timing variability occurs for parameter values that are largely consistent with measured or inferred physiological ranges [20, 22, 46]. Thus, the same regulatory interaction that increases timing fluctuations under a steady-state-scaled threshold can reduce them when transcription is tuned to reach a fixed absolute threshold. Beyond its effects on timing precision, the absolute-threshold strategy also changes the information content of the FPT distribution. In particular, we find that miRNA–target interactions can increase the information content relative to both the unregulated system and the relative-threshold strategy. Although quantitatively modest, this enhancement is systematic and depends on the interaction strength, reaching a maximum at intermediate interaction strengths. Notably, the increase in information content occurs in the same parameter regime in which timing variability is reduced, and both effects become more pronounced as the target mRNA becomes less stable relative to the miRNA.

These findings reveal that the relationship between speed and precision in miRNA-mediated regulation is not an intrinsic trade-off, but depends on the interplay between the regulatory kinetics and the definition of the expression threshold. In particular, adjusting target transcription to an absolute threshold can turn miRNA-mediated titration into a mechanism that not only accelerates target expression but also suppresses its timing variability. This suggests a possible role for negative post-transcriptional regulation in establishing precise expression timing, beyond its conventional role in controlling mean expression levels.

From an information-theoretic perspective, our findings suggest that miRNA-mediated regulation may also influence how temporal information is encoded in gene expression dynamics. By shaping the statistical structure of first-passage-time distributions, regulatory interactions can alter the amount of information required to describe the timing of target expression relative to a memoryless Poisson process. Such changes may have implications for the temporal encoding of signals and for the availability of timing information to downstream cellular processes. In particular, more sharply defined and informative expression times could facilitate the coordination of downstream regulatory events, although establishing an increase in information transfer efficiency would require explicitly considering the coupling between upstream signals and downstream responses.

Since regulatory circuits are shaped by evolution, an intriguing question is whether some miRNA-mediated negative regulatory interactions have been selected, at least in part, for their ability to improve the precision of cellular timing. Testing this possibility will require quantitative comparisons between our theoretical predictions and measurements of target expression dynamics in living cells. More broadly, experiments in which the target transcription rate and the threshold are independently controlled could help establish whether the predicted reduction in timing variability is exploited in physiological regulatory circuits.

## VII. AUTHOR CONTRIBUTIONS STATEMENT

SG and CB conceptualised and supervised the work. RR and SG wrote and ran the numerical codes and performed the analytical calculations. All authors participated into discussions and problem solving. SG and CB wrote the manuscript. All authors reviewed and approved the manuscript.

Claude AI (Opus 5.5) has been used for bibliographic search, figure making and language polishing. All ideas and codes have been conceived by the authors.

## VIII. DATA AVAILABILITY STATEMENT

All codes used in this manuscript along with the simulation outcomes are available on request.

## IX. ACKOWLEDGMENTS

The authors would like to thank Raphaël Voituriez for useful discussions and references.

## References

[1] J. Lewis, J. Slack, and L. Wolpert, Thresholds in development, Journal of Theoretical Biology 65, 579 (1977).

[2] B. Stern and P. Nurse, A quantitative model for the cdc2 control of s phase and mitosis in fission yeast, Trends in Genetics 12, 345 (1996).

[3] D. L. Satinover, D. L. Brautigan, and P. T. Stukenberg, Aurora-a kinase and inhibitor-2 regulate the cyclin threshold for mitotic entry in xenopus early embryonic cell cycles, Cell cycle 5, 2268 (2006).

[4] M. Kracikova, G. Akiri, A. George, R. Sachidanandam, and S. Aaronson, A threshold mechanism mediates p53 cell fate decision between growth arrest and apoptosis, Cell Death & Differentiation 20, 576 (2013).

[5] A. L. Paek, J. C. Liu, A. Loewer, W. C. Forrester, and G. Lahav, Cell-to-cell variation in p53 dynamics leads to fractional killing, Cell 165, 631 (2016).

[6] L. Ham, M. A. Coomer, K. Öcal, R. Grima, and M. P. Stumpf, A stochastic vs deterministic perspective on the timing of cellular events, Nature Communications 15, 5286 (2024).

[7] N. Rosenfeld, M. B. Elowitz, and U. Alon, Negative autoregulation speeds the response times of transcription networks, Journal of molecular biology 323, 785 (2002).

[8] K. R. Ghusinga, J. J. Dennehy, and A. Singh, First-passage time approach to controlling noise in the timing of intracellular events, Proceedings of the National Academy of Sciences 114, 693 (2017).

[9] A. Dal Co, M. C. Lagomarsino, M. Caselle, and M. Osella, Stochastic timing in gene expression for simple regulatory strategies, Nucleic acids research 45, 1069 (2017).

[10] M. Shreshtha, A. Surendran, and A. Ghosh, Estimation of mean first passage time for bursty gene expression, Physical biology 13, 036004 (2016).

[11] K. Biswas, M. Shreshtha, A. Surendran, and A. Ghosh, First-passage time statistics of stochastic transcription process for time-dependent reaction rates, The European Physical Journal E 42, 24 (2019).

[12] S. Redner, A guide to first-passage processes (Cambridge university press, 2001).

[13] R. Metzler, S. Redner, and G. Oshanin, First-passage phenomena and their applications, Vol. 35 (World Scientific, 2014).

[14] R. C. Lee, R. L. Feinbaum, and V. Ambros, The C. elegans heterochronic gene lin-4 encodes small RNAs with antisense complementarity to lin-14, Cell 75, 843 (1993), 8252621.

[15] D. P. Bartel, MicroRNAs: Genomics, Biogenesis, Mechanism, and Function, Cell 116, 281 (2004).

[16] L. C. Laurent, Micrornas in embryonic stem cells and early embryonic development, Journal of cellular and molecular medicine 12, 2181 (2008).

[17] Y. Cui, Y. Qi, L. Ding, S. Ding, Z. Han, Y. Wang, and P. Du, mirna dosage control in development and human disease, Trends in Cell Biology 34, 31 (2024).

[18] M. T. Di Martino, P. Tagliaferri, and P. Tassone, Microrna in cancer therapy: breakthroughs and challenges in early clinical applications, Journal of Experimental & Clinical Cancer Research 44, 126 (2025).

[19] R. Rupaimoole and F. J. Slack, MicroRNA therapeutics: towards a new era for the management of cancer and other diseases, Nat. Rev. Drug Discovery 16, 203 (2017).

[20] V. Siciliano, I. Garzilli, C. Fracassi, S. Criscuolo, S. Ventre, and D. Di Bernardo, Mirnas confer phenotypic robustness to gene networks by suppressing biological noise, Nature communications 4, 2364 (2013).

[21] M. Osella, C. Bosia, D. Corá, and M. Caselle, The Role of Incoherent MicroRNA-Mediated Feedforward Loops in Noise Buffering, PLoS Comput. Biol. 7, e1001101 (2011).

[22] S. Mukherji, M. S. Ebert, G. X. Zheng, J. S. Tsang, P. A. Sharp, and A. Van Oudenaarden, Micrornas can generate thresholds in target gene expression, Nature genetics 43, 854 (2011).

[23] J. M. Schmiedel, S. L. Klemm, Y. Zheng, A. Sahay,N. Blüthgen, D. S. Marks, and A. van Oudenaarden, MicroRNA control of protein expression noise, Science 348, 128 (2015).

[24] C. Bosia, F. Sgrò, L. Conti, C. Baldassi, D. Brusa, F. Cavallo, F. D. Cunto, E. Turco, A. Pagnani, and R. Zecchina, RNAs competing for microRNAs mutually influence their fluctuations in a highly non-linear microRNA-dependent manner in single cells, Genome Biol. 18, 1 (2017).

[25] M. Del Giudice, S. Bo, S. Grigolon, and C. Bosia, On the role of extrinsic noise in microRNA-mediated bimodal gene expression, PLoS Comput. Biol. 14, e1006063 (2018).

[26] L. Wang, W. Xu, S. Zhang, G. C. Gundberg, C. R. Zheng, Z. Wan, K. Mustafina, F. Caliendo, H. Sandt, R. Kamm, et al., Sensing and guiding cell-state transitions by using genetically encoded endoribonuclease-mediated microrna sensors, Nature Biomedical Engineering 8, 1730 (2024).

[27] X. Wang, mirdb: a microrna target prediction and functional annotation database with a wiki interface, Rna 14, 1012 (2008).

[28] C. Bosia, A. Pagnani, and R. Zecchina, Modelling competing endogenous rna networks, PloS one 8, e66609 (2013).

[29] M. Figliuzzi, E. Marinari, and A. De Martino, Micrornas as a selective channel of communication between competing rnas: a steady-state theory, Biophys. J.

[30] A. Martirosyan, M. Figliuzzi, E. Marinari, and A. De Martino, Probing the limits to microrna-mediated control of gene expression, PLoS computational biology 12, e1004715 (2016).

[31] K. Biswas and A. Ghosh, First passage time in posttranscriptional regulation by multiple small rnas, The European Physical Journal E 44, 16 (2021).

[32] E. Ferro, C. L. Szischik, A. C. Ventura, and C. Bosia, The advantage of periodic over constant signalling in microrna-mediated regulation, Nucleic Acids Research 53, 19 (2025).

[33] R. Grima, A study of the accuracy of moment-closure approximations for stochastic chemical kinetics, J. Chem. Phys. 136, 154105 (2012).

[34] S. Grigolon, F. Di Patti, A. De Martino, and E. Marinari, Noise processing by microrna-mediated circuits: the incoherent feed-forward loop, revisited, Heliyon 2 (2016).

[35] N. G. Van Kampen, Stochastic Processes in Physics and Chemistry (North Holland, 2007).

[36] D. T. Gillespie, A general method for numerically simulating the stochastic time evolution of coupled chemical reactions, J. Comput. Phys. 22, 403 (1976).

[37] A. J. Siegert, On the first passage time probability problem, Physical Review 81, 617 (1951).

[38] T. Guérin, N. Levernier, O. Bénichou, and R. Voituriez, Mean first-passage times of non-markovian random walkers in confinement, Nature 534, 356 (2016).

[39] W. R. Inc., Mathematica, Version 14.3, champaign, IL, 2025.

[40] E. R. Kingston and D. P. Bartel, Global analyses of the dynamics of mammalian microrna metabolism, Genome research 29, 1777 (2019).

[41] B. Reichholf, V. A. Herzog, N. Fasching, R. A. Manzenreither, I. Sowemimo, and S. L. Ameres, Time-resolved small rna sequencing unravels the molecular principles of microrna homeostasis, Molecular cell 75, 756 (2019).

[42] D. J. Irvine, M. A. Purbhoo, M. Krogsgaard, and M. M. Davis, Direct observation of ligand recognition by t cells, Nature 419, 845 (2002).

[43] T. Gregor, D. W. Tank, E. F. Wieschaus, and W. Bialek, Probing the limits to positional information, Cell 130, 153 (2007).

[44] B. Schwanhäusser, D. Busse, N. Li, G. Dittmar, J. Schuchhardt, J. Wolf, W. Chen, and M. Selbach, Global quantification of mammalian gene expression control, Nature 473, 337 (2011).

[45] A. Raj, S. A. Rifkin, E. Andersen, and A. Van Oudenaarden, Variability in gene expression underlies incomplete penetrance, Nature 463, 913 (2010).

[46] P. Milo, Cell Biology by the Numbers (Taylor & Francis, Andover, England, UK, 2015).

